# Ultra-fine recombination landscape of rice

**DOI:** 10.64898/2026.12.14.774011

**Authors:** Cécile Triay, Alice Boizet, Karine Labadie, Stefan Engelen, Natalia Franco, Mathias Lorieux

## Abstract

Establishing recombination landscapes is essential in modern breeding. In rice, crossover (CO) positions have been mapped at various resolution levels. We built an ultra-high-density genetic map from an F2 population of 1,972 individuals derived from an *indica* × *tropical japonica* cross (IR64 × Azucena), using shallow whole-genome sequencing (about 3.6X per plant) followed by imputation with NOISYmputer. The map contains 1,178,205 SNPs (1/ 322 bp on average) and 63,788 COs, and spans 1,620 cM (∼234 kbp/cM). Against 20X sequencing data of 20 individuals, 97.6% of breakpoints on chromosome 1 were recovered, with a median positional error of 375 bp, or one SNP. A map from 212 SSD lines of the same cross (1,452 cM) matched a previous high-quality GBS map closely. The proportion of F2 individuals with no CO on a chromosome was always below the Poisson expectation and rose about ten-fold from the largest to the smallest chromosome. COs were strongly clustered, and HDBSCAN clustering identified recombination hotspots covering 8 to 14% of each chromosome. The apparent excess of hotspots on long arms was largely explained by arm length. Precision was lowest in nearly monomorphic regions, which are also the most recombinogenic. This dataset provides an excellent base for relating CO occurrence to genomic features, structural variation and segregation distortion in rice.

## Introduction

Recombination maps, although invented more than a century ago by Alfred Sturtevant^1^, are still indispensable in today’s genetics. They are the basis for mapping of genes and quantitative trait loci (QTL), and numerous applications in plant and animal breeding as well as human genetics. Notably, genetic maps allow analysis of the recombination landscape of a species, that is, how the crossovers (COs) are distributed along the chromosomes, which is of primary importance in breeding.

Due to the importance of rice (*Oryza sativa* L.) for human nutrition and economical aspects, a large number of gene- and molecular markers-based genetic maps were constructed for this crop. One of the most significant milestones in rice genetics was the construction of an integrated physical and genetic map of the rice genome in the early 2000s. This map, based on the inter-subspecific cross Nipponbare (temperate japonica group) × Kasalath (indica group), combined bacterial artificial chromosome (BAC) fingerprint-based physical mapping with genetic marker data, providing a comprehensive framework for sequencing and functional studies^2^. The integrated map greatly facilitated the rice genome sequencing project and enabled map-based cloning of agronomically important genes, serving as a reference for comparative genomics among grasses. Other advances also included comprehensive transcripts mapping, where thousands of expressed sequence tag (EST) markers were mapped onto the rice genome. This approach increased the marker density, filled gaps in the physical map, and allowed for the placement of previously unmapped genomic regions, including centromeres^3^.

More recently, genotyping-by-sequencing (GBS)^4^ has greatly improved the density of genetic maps, allowing placement of tens of thousands of markers, mostly single-nucleotide polymorphisms (SNPs) and small indels. For instance, GBS allowed the construction of a rice genetic map with 30,984 SNPs^5^, and the genotyping of a nested-association mapping (NAM) population composed of ∼2,000 recombinant inbred lines (RILs), using a modified version of GBS, called flexible and scalable GBS (fsGBS)^6^, with 40k-80k marker per sub-population^7^. Whole-genome sequencing (WGS) was applied to genetic mapping for the first time in rice in 2009^8^; however, the very low sequencing depth – due to the cost of sequencing at the time – only allowed identifying about 1,000 markers. The drastic drop of sequencing costs now allows it to produce much more reads per sample. Coupled with proper imputation and correction algorithms^9–11^, this technology can reveal hundreds of thousands to millions of markers in a single cross.

While developing genetic maps, the choice of the parental lines of the cross is of uppermost importance. Crosses between genetically distant genotypes often involve sterility genes accumulated by separate evolution: their genetic mapping allows location of these genes through the analysis of segregation distortion along the chromosomes^12^. Moreover, in distant crosses, the high degree of parental polymorphism translates into more QTLs in segregation, and better precision of QTL positions. They also allow representing diverse and numerous situations in terms of genomic structural variation, allowing to connect structural variants (SVs) with CO occurrence frequency.

In this study, we present an ultra-high density genetic map for a distant *indica* × *japonica* cross of rice, based on shallow short-read sequencing of a large F2 population (*n*=2,000) followed by advanced imputation, allowing the identification and high-precision location of nearly 60,000 COs. This allows us to describe the recombination landscape in rice with unprecedented accuracy. It will provide the basis for better understanding of the genomic features related to meiotic crossover occurrence.

## Results

### Raw data

The sequencing workflow produced a total of 9,931,603,036 valid sequences, which converts to approximately 2.98 tera-bases, and to 2.83 tera-bases after sub-sampling to 3X-coverage of the 20 F2 samples that were more deeply sequenced (Supplementary data S1).

Given an estimated genome size of 395-400 Mbp, which slightly varies among F2 individuals, due to the different sizes of the parental genome contributions, the average sequencing depth was estimated at approximately 3.57X, taking an average genome size of 397.5Mbp. Very few individuals were sequenced at <2X or >5X. Thus, the goal of reaching at least 2X per individual was largely attained (Supplementary data S1).

### SNP markers density

In the F2 population, the number of SNPs identified by our Snakemake pipeline, after SNP calling, without imputation, was 2,177,177. The additional filtering steps operated by NOISYmputer retained 1,178,205 SNPs. This represents a final SNP density of, on average, 1 SNP every ∼322 bp, providing excellent genetic marker density for CO mapping (Supplementary data S2a).

In the SSD, there were 2,158,186 raw SNPs, and the additional filtering steps retained 1,407,931 SNPs, which converts to a final SNP density of, on average, 1 SNP every ∼269 bp (Supplementary data S2b).

### Genotype frequencies and segregation distortion

The overall genotype frequencies after imputation observed in the F2 population departed locally from the expected 1:2:1 ratio: 26.7% homozygous IR64 (HMZ A), 23.3% homozygous Azucena (HMZ B), and 50% heterozygous (HTZ). The largest discrepancy between HMZ A and HMZ B frequencies was observed on chromosome 3, in the same region as previously reported for the same cross^7^ (Figure 1a, 1b).

**Figure 1a.**
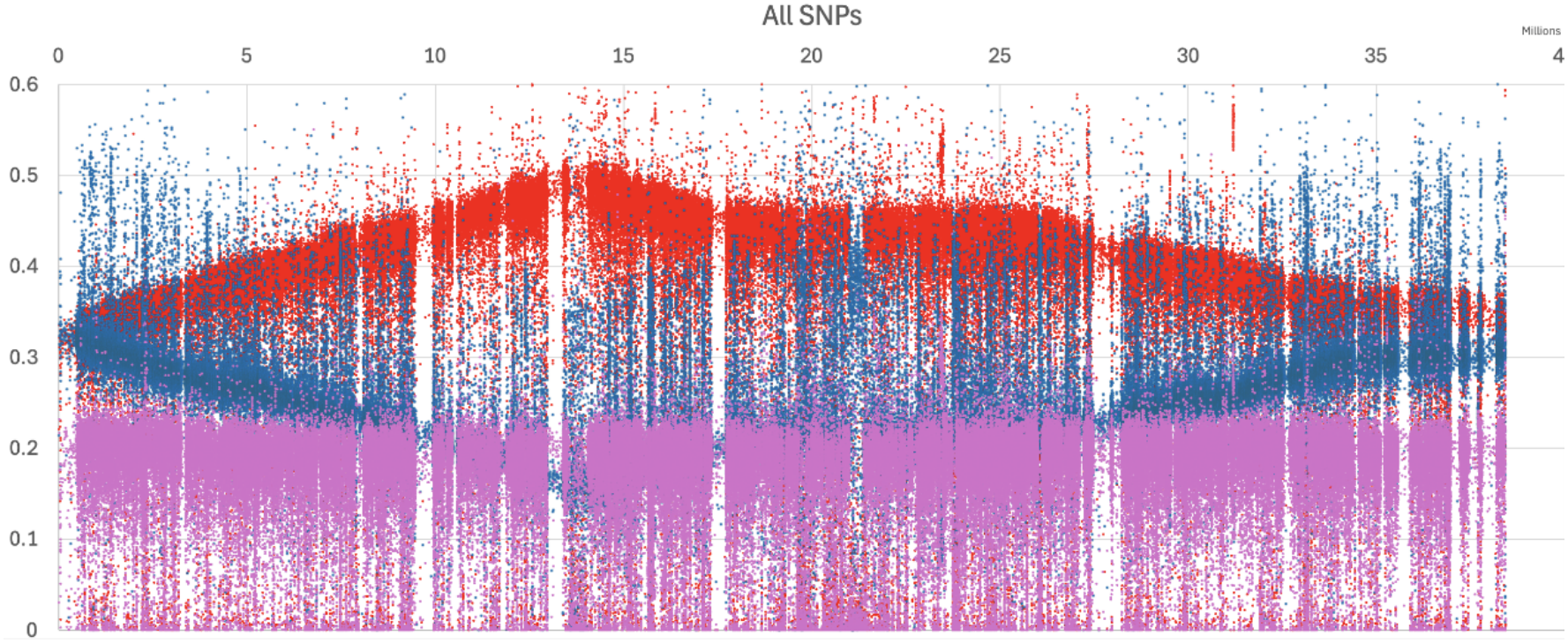
Genotypic frequencies in the F2 population, for the unimputed data of chromosome 3. Red: HMZ A; blue: HMZ B; pink: HTZ

**Figure 1b.**
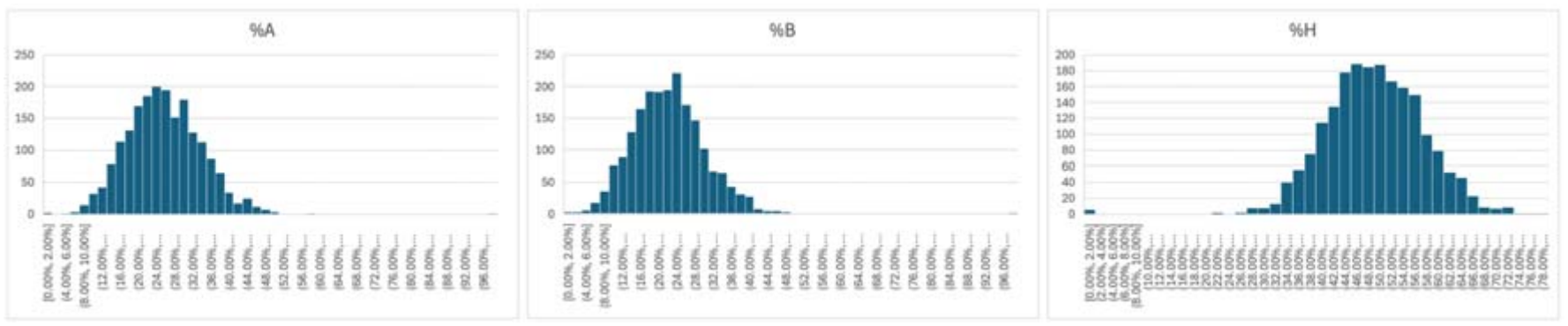
Genotypic frequencies in the F2 population, for the imputed data of chromosome 3.

Overall, there was much more variation between chromosomes in HMZ A% and HMZ B% than in HTZ%, indicating that the HTZ genotype is generally much less affected by differential viability (Supplementary data S3).

### Map size

The final estimated map size in the F2 population was 1,620 cM, 100 cM (+6.6%) longer than the expected pseudo-map calculated based on chromosome-specific ratios observed in the Nipponbare Kasalath map^13^ (Table 1a). The average physical-to-genetic ratio was 234 kbp/cM, ranging from 212 kbp/cM (chr02) to 272 kbp/cM (chr11).

**Table 1a.** F2 map details with a comparison of the observed map size compared to the expected map size, *n*= 1,972.

| **chromosome** | **chr. size (bp)** | **nbCOs** | **pseudo map size (cM)** | **F2 map size (cM)** | **difference (cM)** | **difference (%)** | **SNPs** | **kbp/cM** | **SNP density (bp/interval)** |
|---|---|---|---|---|---|---|---|---|---|
| chr01 | 44,010,365 | 8,056 | 184.0 | 204.7 | 20.7 | 11.24% | 152,193 | 215.0 | 289.2 |
| chr02 | 36,467,871 | 6,771 | 154.6 | 171.79 | 17.2 | 11.11% | 123,447 | 212.3 | 295.4 |
| chr03 | 38,416,207 | 7,098 | 173.0 | 180.2 | 7.2 | 4.19% | 130,501 | 213.2 | 294.4 |
| chr04 | 34,192,274 | 5,524 | 122.6 | 140.37 | 17.8 | 14.50% | 91,406 | 243.6 | 374.1 |
| chr05 | 30,944,404 | 5,154 | 117.8 | 130.96 | 13.2 | 11.18% | 83,376 | 236.3 | 371.1 |
| chr06 | 31,159,977 | 5,278 | 120.2 | 134.01 | 13.9 | 11.53% | 102,580 | 232.5 | 303.8 |
| chr07 | 29,299,777 | 5,115 | 114.5 | 130.15 | 15.7 | 13.68% | 88,061 | 225.1 | 332.7 |
| chr08 | 29,164,245 | 4,757 | 119.7 | 121.05 | 1.3 | 1.11% | 89,016 | 240.9 | 327.6 |
| chr09 | 23,090,163 | 3,745 | 98.7 | 95.27 | -3.4 | -3.49% | 78,368 | 242.4 | 294.6 |
| chr10 | 25,013,565 | 3,852 | 88.4 | 97.61 | 9.2 | 10.45% | 68,784 | 256.3 | 363.7 |
| chr11 | 30,149,315 | 4,406 | 123.0 | 111.01 | -12.0 | -9.73% | 96,340 | 271.6 | 312.9 |
| chr12 | 27,486,388 | 4,032 | 102.9 | 102.45 | -0.5 | -0.48% | 74,133 | 268.3 | 370.8 |
| **Sum** | **379,394,551** | **63,788** | **1,519** | **1,620** | **100.2** |  | **1,178,205** |  |  |
| **Average** | **31,616,213** |  | **127** | **135** | **8** | **6.60%** |  | **234.3** | **322.0** |

The SSD map of the same cross was 1,452 cM and matched very closely (+0.86%) with the map size of the same population obtained by high-quality GBS (1,440 cM) and with the average of 10 SSD populations (1,431 cM)^7^ (Table 1b). This is a strong indication that the imputation pipeline generated high-quality data, even for F2 genotypes that are much more difficult to impute than SSDs.

**Table 1b.** SSD map details with a comparison of the observed map size compared to the expected map size, *n* = 212.

| **chr** | **size (Mbp)** | **nbCOs** | **HQ-fsGBS map** | **SSD map size (cM)** | **difference (cM)** | **difference (%)** | **SNPs** | **kbp/cM** | **SNP density (bp/interval)** |
|---|---|---|---|---|---|---|---|---|---|
| chr01 | 44,010,365 | 795 | 187.8 | 182.77 | -5.1 | -2.70% | 177,030 | 240.8 | 248.6 |
| chr02 | 36,467,871 | 643 | 150.3 | 150.32 | 0.1 | 0.04% | 143,755 | 242.6 | 253.7 |
| chr03 | 38,416,207 | 760 | 172.1 | 178.62 | 6.5 | 3.77% | 126,795 | 215.1 | 303.0 |
| chr04 | 34,192,274 | 548 | 126.1 | 126.92 | 0.8 | 0.61% | 118,733 | 269.4 | 288.0 |
| chr05 | 30,944,404 | 535 | 122.0 | 124.46 | 2.4 | 1.99% | 96,021 | 248.6 | 322.3 |
| chr06 | 31,159,977 | 496 | 117.3 | 115.55 | -1.7 | -1.49% | 121,981 | 269.7 | 255.4 |
| chr07 | 29,299,777 | 518 | 119.9 | 118.51 | -1.4 | -1.18% | 113,494 | 247.2 | 258.2 |
| chr08 | 29,164,245 | 441 | 101.4 | 103.17 | 1.8 | 1.74% | 110,836 | 282.7 | 263.1 |
| chr09 | 23,090,163 | 354 | 81.3 | 81.88 | 0.6 | 0.76% | 93,820 | 282.0 | 246.1 |
| chr10 | 25,013,565 | 383 | 82.4 | 89.24 | 6.9 | 8.32% | 81,935 | 280.3 | 305.3 |
| chr11 | 30,149,315 | 372 | 89.1 | 84.97 | -4.2 | -4.67% | 126,690 | 354.8 | 238.0 |
| chr12 | 27,486,388 | 414 | 90.1 | 95.81 | 5.7 | 6.34% | 96,841 | 286.9 | 283.8 |
| **Sum** | **379,394,551** | **6,259** | **1,440** | **1,452** | **12.3** |  | **1,407,931** |  |  |
| **Average** | **31,616,213** | **522** | **120** | **121.0** | **1.0** | **0.86%** |  | **261.3** | **269.5** |

### Mapping of crossovers

The comparison of the imputed COs in the pseudo-3X F2 samples (in chromosome 1) with the observed COs in their 20X counterparts allied us to estimate how close the imputation was to the “groundtruth” data. After imputation, among the 85 real breakpoints observed on the first chromosome, 83 were correctly detected by NOISYmputer (97.6%). Though two false negatives were reported, they actually both correspond to the same region in the same sample (around 23.5 Mb in BEG). Moreover, this region was already confusing in the 20X samples as it corresponds to a double crossover in a restrained region. Also, no false positive breakpoint was detected. The precision of breakpoint position estimations was also excellent (Table 2; Supplementary data S4) with an average distance to the true breakpoint of 1,495bp (median: 375bp) to the observed position based on the 20X sequencing data. This represents an average distance of 2 SNPs to the real breakpoint position, with a median at 1.

**Table 2.** Precision of breakpoints position estimation with NOISYmputer versus the 20X samples.

|  | **Absolute average position difference with 20X Breakpoint Estimate (bp)** | **Average distance between SNPs in breakpoint region (bp)** | **Number of SNP discrepancy from real position** | **NOISYmputer breakpoint window length (bp)** | **20X best estimate of breakpoint window length (bp)** |
|---|---|---|---|---|---|
| Mean | 1495 | 2077 | 2 | 2979 | 3298 |
| Median | 375 | 349 | 1 | 589 | 773 |

### Centromere estimation

The pseudo-centromeric regions, which contain no crossovers and were excluded from recombination-rate analyses, ranged from 1.2 to 5.0 Mb and represented 5 to 8% of chromosome length on eleven chromosomes (Table 3). Chromosome 8 had the largest pseudo-centromere, which spanned 5.0 Mb (17% of the chromosome), two to three times larger than expected from the other chromosomes.

**Table 3.** Pseudo-centromere estimation of the twelve rice chromosomes based on the CentO and CRR density and the count of recombination events per base pair.

| **Chromosome** | **Pseudo-centromere start (bp)** | **Pseudo-centromere stop (bp)** | **pseudo-centromere length (bp)** | **% of pseudo-centromere on total chromosome size** |
|---|---|---|---|---|
| chr01 | 15,919,761 | 18,239,439 | 2,319,678 | 0.05 |
| chr02 | 13,248,702 | 15,311,514 | 2,062,812 | 0.06 |
| chr03 | 19,335,821 | 22,206,162 | 2,870,341 | 0.07 |
| chr04 | 7,954,896 | 9,934,388 | 1,979,492 | 0.06 |
| chr05 | 11,317,384 | 13,733,737 | 2,416,353 | 0.08 |
| chr06 | 14,220,988 | 16,615,722 | 2,394,734 | 0.08 |
| chr07 | 11,247,991 | 12,963,261 | 1,715,270 | 0.06 |
| chr08 | 11,815,462 | 16,843,454 | 5,027,992 | 0.17 |
| chr09 | 2,735,291 | 3,944,147 | 1,208,856 | 0.05 |
| chr10 | 8,137,934 | 10,117,294 | 1,979,360 | 0.08 |
| chr11 | 11,483,833 | 13,951,841 | 2,468,008 | 0.08 |
| chr12 | 10,917,501 | 12,954,270 | 2,036,769 | 0.07 |

### Recombination landscape

The F2 population carried 63,788 crossovers in 1,972 individuals (32.3 per individual), consistent with the 1,620 cM map (1,620/50). This is about 8.5% more than the SSD map of the same cross in the NAM study (1,493 cM; 29.9 crossovers per sample)^7^. The distribution of crossover numbers was shifted slightly to the right of the Poisson expectation based on the Nipponbare × Kasalath map (30.4 per individual), with a depleted left tail (Figure 2).

**Figure 2.**
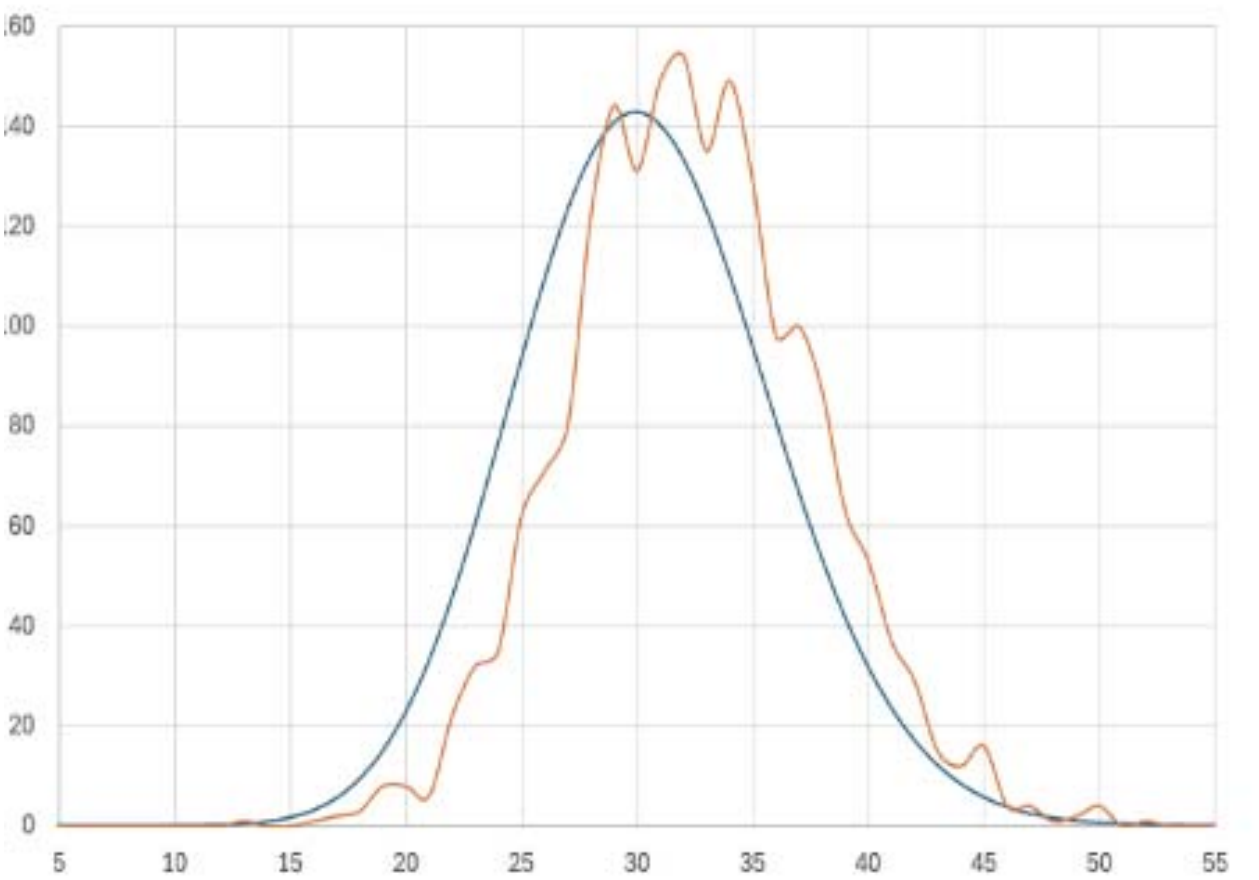
Distribution of observed crossovers in the F2 population (orange) versus expected crossovers (Poisson distribution) based on the Nipponbare x Kasalath map (blue)

The proportion of F2 individuals with no crossover on a given chromosome was always lower than the Poisson expectation (observed/expected ratio 0.23 to 0.76) and increased about ten-fold with decreasing chromosome size, from 0.8% on chromosome 1 to 8.8% on chromosome 9 (R^2^ = 0.90 for the second-order trend; Table 4, Figure 3). Chromosome 11 had the highest observed/expected ratio (0.76), which agrees with its being the chromosome with the lowest recombination rate (271.6 kbp/cM).

**Figure 3.**
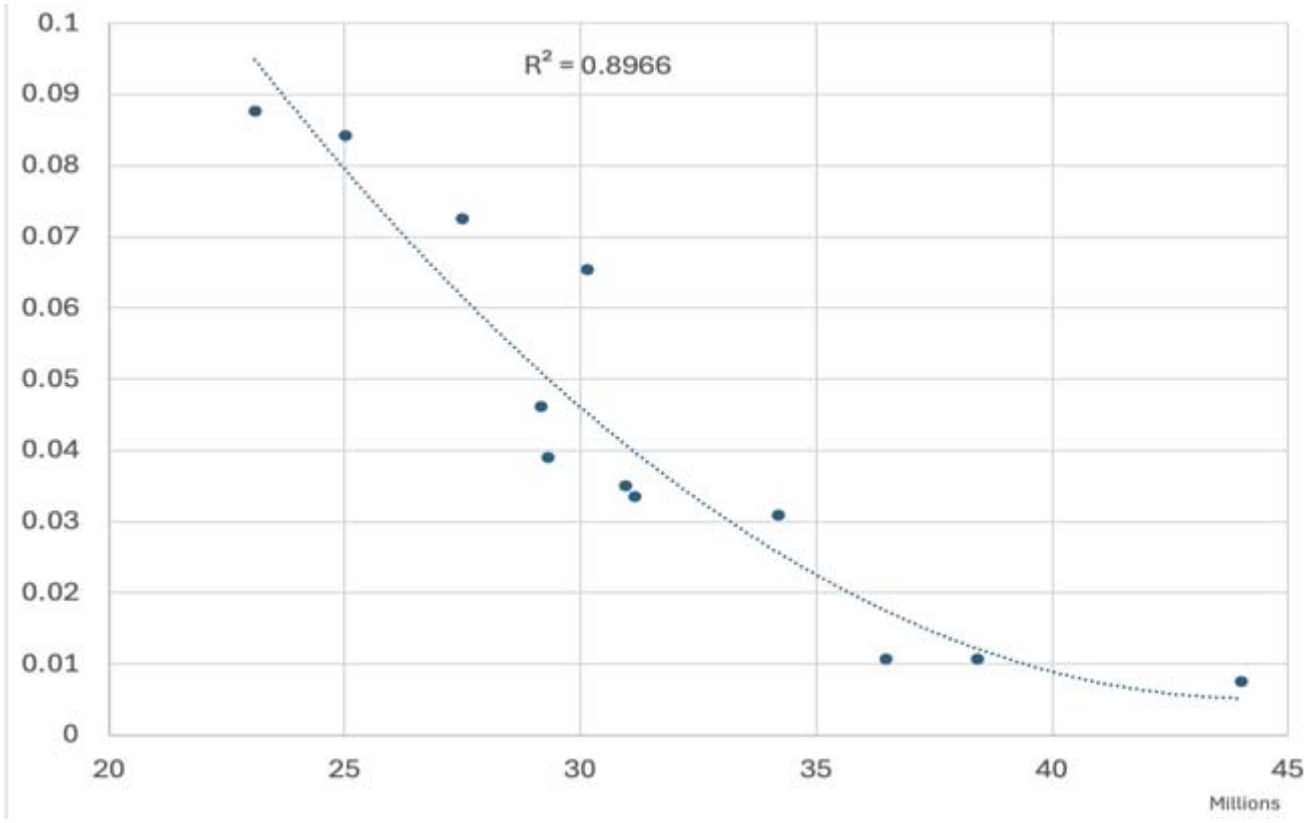
Proportion of the F2 population with no observed crossover (Y axis), against chromosome size (Mbp). The trendline was fitted with a polynomial of order 2

**Table 4.**
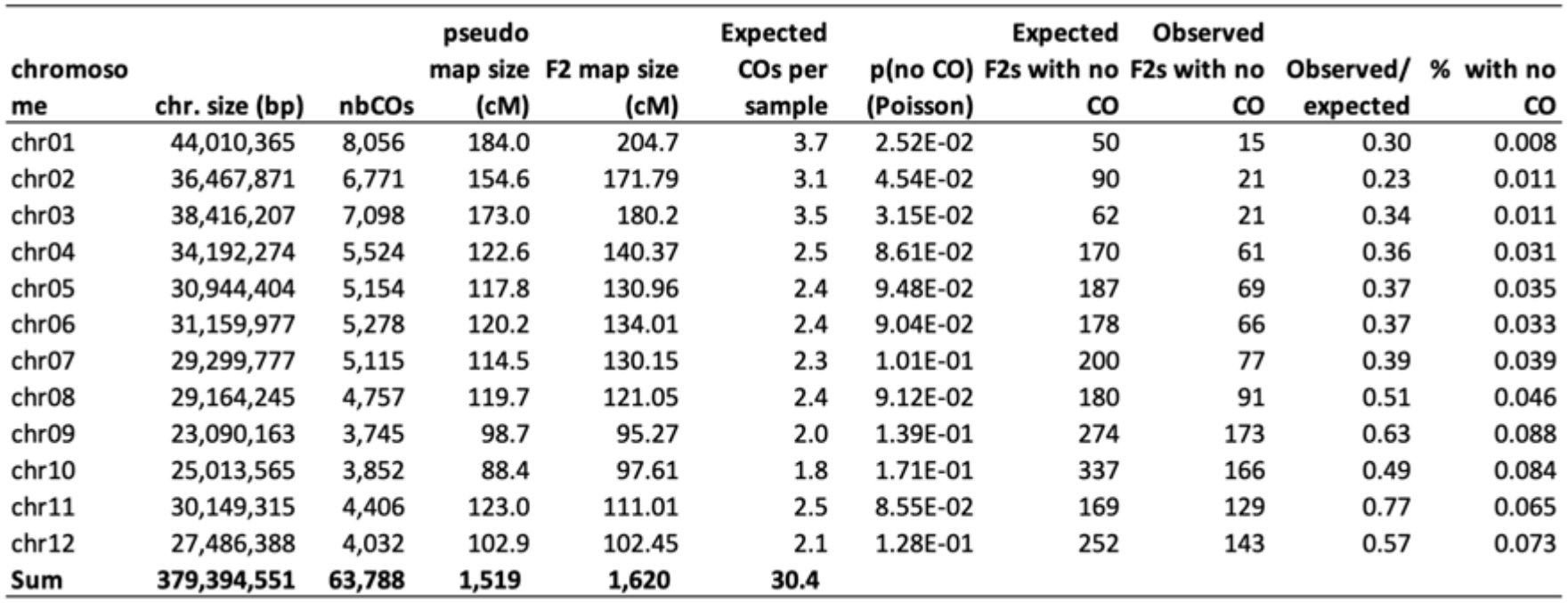
Expected and observed crossovers in the F2 population.

| **chromosome** | **chr. size (bp)** | **nbCOs** | **pseudo map size (cM)** | **F2 map size (cM)** | **Expected COs per sample** | **p(no CO) (Poisson)** | **Expected F2s with no CO** | **Observed F2s with no CO** | **Observed/expected** | **% with no CO** |
|---|---|---|---|---|---|---|---|---|---|---|
| chr01 | 44,010,365 | 8,056 | 184.0 | 204.7 | 3.7 | 2.52E-02 | 50 | 15 | 0.30 | 0.008 |
| chr02 | 36,467,871 | 6,771 | 154.6 | 171.79 | 3.1 | 4.54E-02 | 90 | 21 | 0.23 | 0.011 |
| chr03 | 38,416,207 | 7,098 | 173.0 | 180.2 | 3.5 | 3.15E-02 | 62 | 21 | 0.34 | 0.011 |
| chr04 | 34,192,274 | 5,524 | 122.6 | 140.37 | 2.5 | 8.61E-02 | 170 | 61 | 0.36 | 0.031 |
| chr05 | 30,944,404 | 5,154 | 117.8 | 130.96 | 2.4 | 9.48E-02 | 187 | 69 | 0.37 | 0.035 |
| chr06 | 31,159,977 | 5,278 | 120.2 | 134.01 | 2.4 | 9.04E-02 | 178 | 66 | 0.37 | 0.033 |
| chr07 | 29,299,777 | 5,115 | 114.5 | 130.15 | 2.3 | 1.01E-01 | 200 | 77 | 0.39 | 0.039 |
| chr08 | 29,164,245 | 4,757 | 119.7 | 121.05 | 2.4 | 9.12E-02 | 180 | 91 | 0.51 | 0.046 |
| chr09 | 23,090,163 | 3,745 | 98.7 | 95.27 | 2.0 | 1.39E-01 | 274 | 173 | 0.63 | 0.088 |
| chr10 | 25,013,565 | 3,852 | 88.4 | 97.61 | 1.8 | 1.71E-01 | 337 | 166 | 0.49 | 0.084 |
| chr11 | 30,149,315 | 4,406 | 123.0 | 111.01 | 2.5 | 8.55E-02 | 169 | 129 | 0.77 | 0.065 |
| chr12 | 27,486,388 | 4,032 | 102.9 | 102.45 | 2.1 | 1.28E-01 | 252 | 143 | 0.57 | 0.073 |
| **Sum** | **379,394,551** | **63,788** | **1,519** | **1,620** | **30.4** |  |  |  |  |  |

#### Raw landscape of crossover positions

Crossover breakpoints appeared to show a clustered pattern along the chromosomes (Figure 4). The number of recombination events per site – apart from the non-recombining sites – ranged from 1 or 2 in most of the genome to more than 40 in the hotspots, with a peak at 95 on the short arm of chromosome 7. Sites above the 97.5th percentile, computed separately for each chromosome arm, formed discrete peaks in the distal regions of most chromosomes.

**Figure 4.**
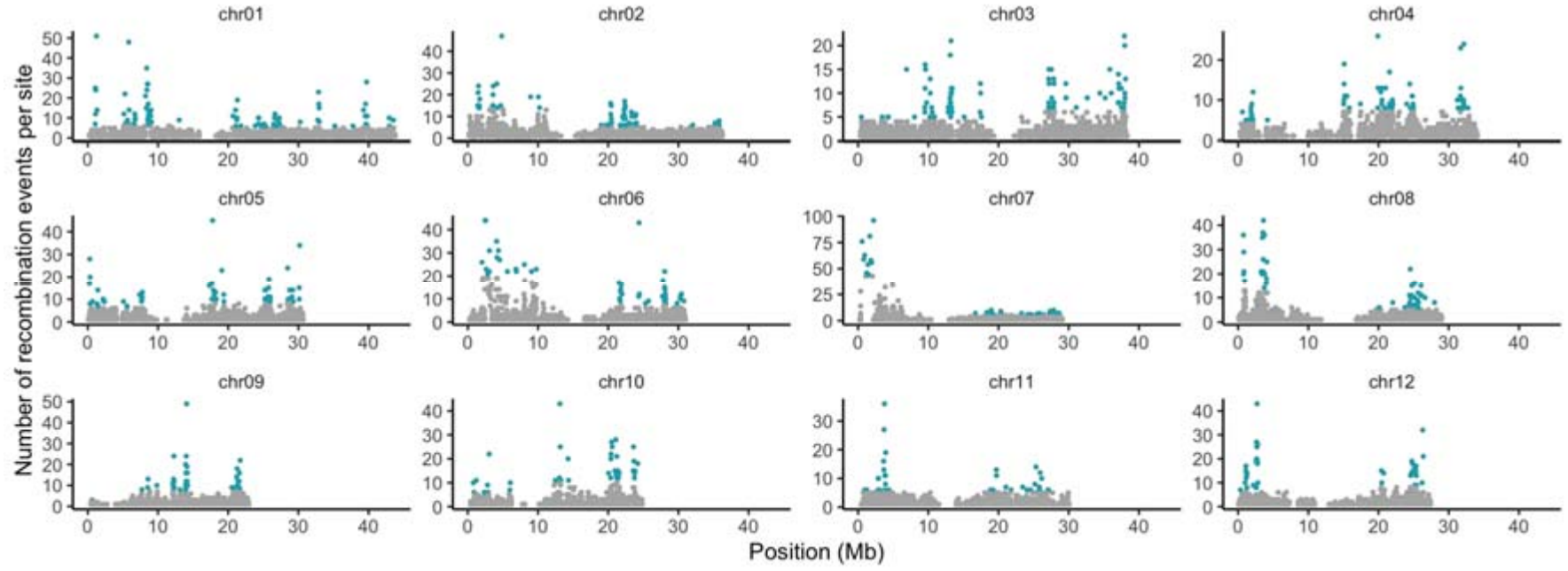
Count of recombination events per site among the 1972 F2 Samples. In blue: sites with recombination higher than the 0.975 quantile, computed per arm per chromosome as both arms of a chromosome do not necessarily have the same recombination activity.

#### Recombination hotspots

The number of clusters identified by HDBSCAN decreased rapidly as the minimum cluster size (minPts) increased and stabilized beyond about 20 to 30 points for most chromosome arms (Figure 5). We used minPts = 25, which gave 263 clusters (161 on long arms and 102 on short arms) and agreed well with the hotspot limits defined visually on chromosome 1. Hotspots covered between 7.9% (chr08) and 13.8% (chr07) of each chromosome (Figure 5).

**Figure 5.**
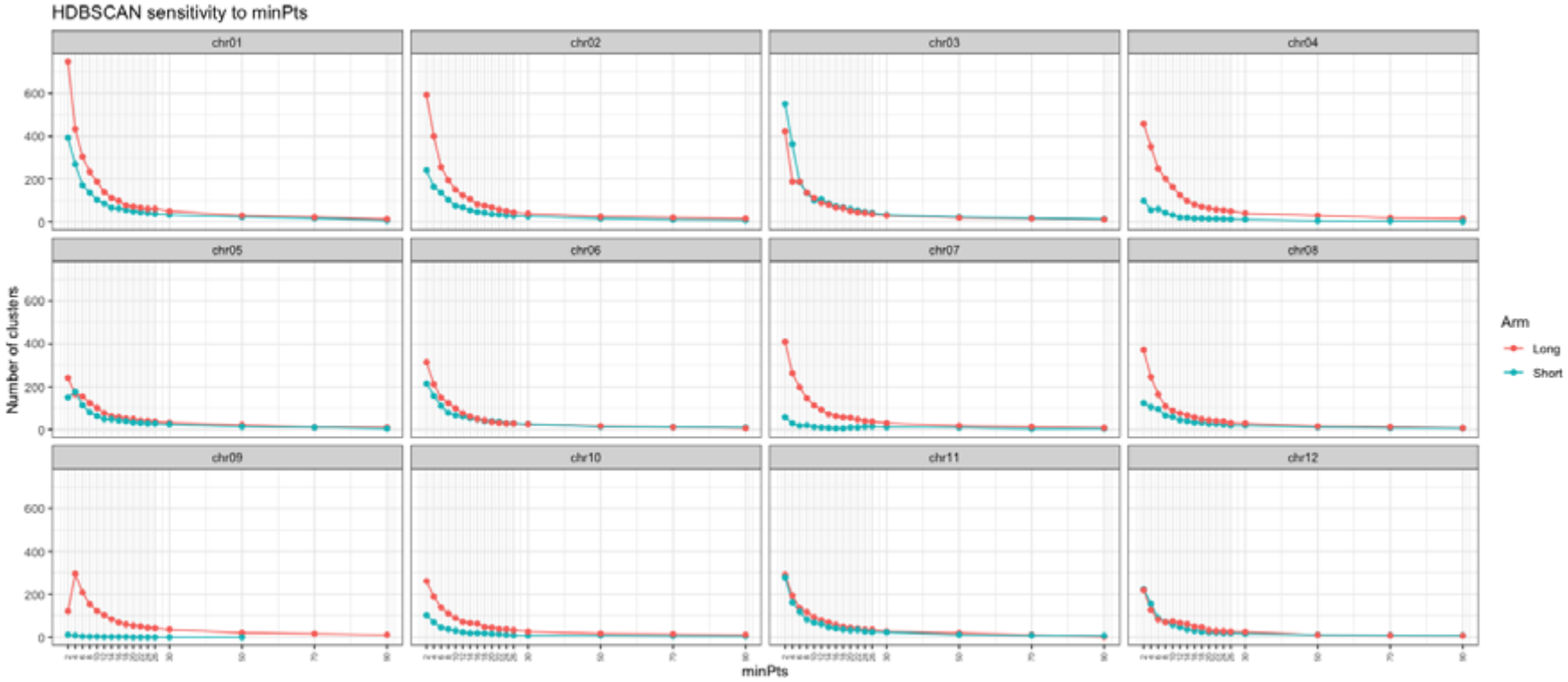
HDBscan sensitivity to the minPts parameter

Hotspot number, size and intensity differed among chromosomes and arms (Figure 6). Long arms carried more hotspots than short arms on eight of the eleven chromosomes with two measurable arms (largest differences: chr04, 21 vs 3; chr10, 12 vs 3). Chromosomes 3 and 6 were the exceptions (16 vs 15 and 12 vs 10 in favour of the short arm), and chromosome 2 was balanced (13 vs 13); the short arm of chromosome 9 was too small to carry hotspots. This pattern largely reflects arm length: when normalized by arm length, long arms carried about 0.6 to 1.1 hotspots per Mb and short arms about 0.4 to 1.0, and only the short arms of chromosomes 4 and 10 (about 0.4 per Mb) were clearly depleted. Note that the short arm of chromosome 3 (19.3 Mb) is longer than its long arm (16.2 Mb), so the arm orientation in the reference may be inverted.

**Figure 6.**
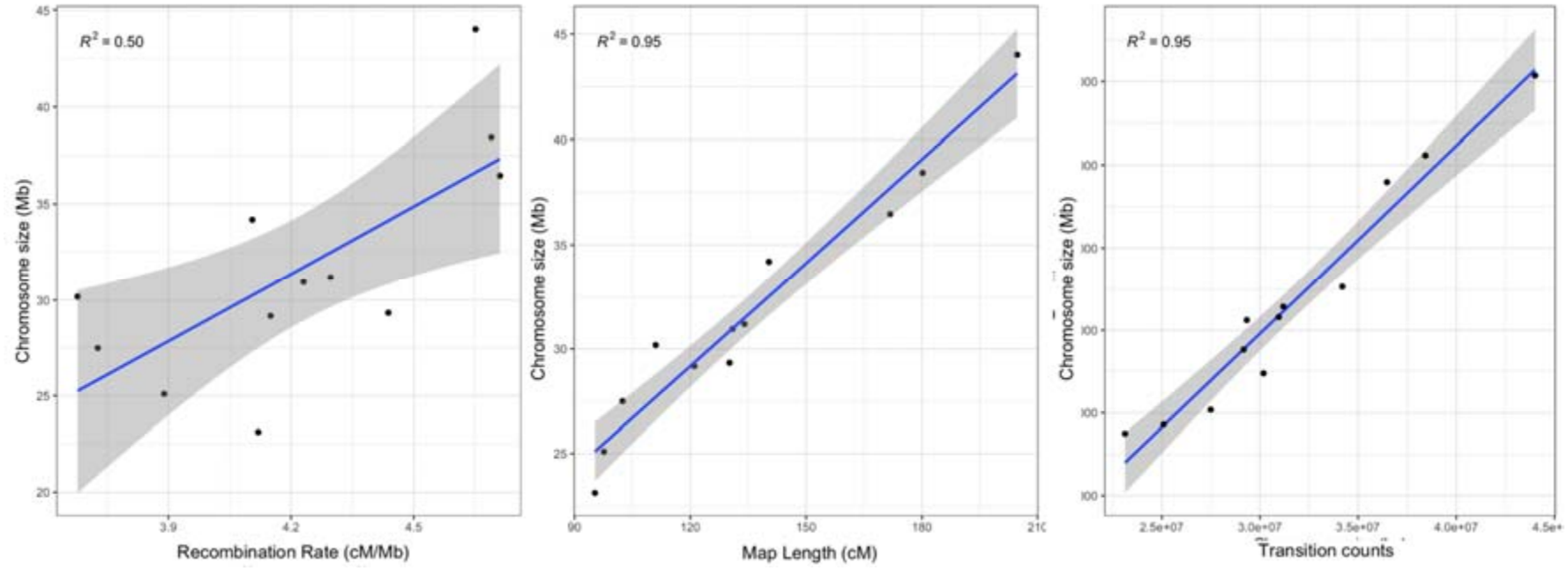
– Local recombination rate, map length and crossover (transition) count (X axis), versus chromosome length

Mean hotspot size was 140 to 290 kb. Hotspots were notably larger on the short arms of chromosomes 7 (about 505 kb) and 11 (about 326 kb), and larger on the long arm of chromosome 10, whereas on chromosome 3 the two arms were similar (about 270 vs 290 kb). Recombination intensity (events per bp within hotspots) was highest on the short arms of chromosomes 6 and 7 (about 0.018 and 0.016) and higher on the long arm on chromosomes 4 and 12. The total length covered by hotspots was similar between the two arms of chromosome 3 (about 4.3 to 4.4 Mb), and was highest on the long arms of chromosomes 1 and 4 and on the short arm of chromosome 7.

## Discussion

### Data quality and imputation

This study combines a large F2 population (1,972 individuals after filtering) with whole-genome sequencing at a ∼3.6X average depth, a deeply sequenced parental reference (about 35X) and imputation with NOISYmputer ^11^, and it yields a map of about 1.18 million SNPs. In the control samples, 97.6% of breakpoints on chromosome 1 were recovered with a median error of 375 bp (one SNP). This demonstrates that low-depth sequencing is sufficient for sub-kilobase crossover precise mapping involving heterozygous genotypes, when depth, parental references and imputation are well matched. In an earlier cross (Kalinga × Kitaake, data not shown), samples below 1X carried too many apparent crossovers, and reliable imputation required more than 1.5X; here nearly all individuals exceeded 2X, which probably explains the quality we observed. The deeper sequencing than in recent WGS-based NAM work^20^ should also improve crossover precision.

### Map size

The F2 map was 6.6% longer than the pseudo-map and 11.6% longer than the SSD map. In theory the F2 and SSD maps of the same cross should have the same length once the SSD map is corrected with the Haldane–Waddington formula^15^. Two explanations are possible. First, the very high SNP density may have captured crossovers that are missed in sparser maps, as the match between our SSD map and the GBS map suggests for the SSD data; this seems the more likely explanation. Second, some false crossovers may have been produced by the imputation of heterozygous backgrounds. The observation that 20X breakpoints on chromosome 1 were more numerous than expected from the SSD map size and were found by NOISYmputer favors the first explanation. A possible confusion with gene conversion events is limited by the small-chunk filtering, but the frequency of short homozygous chunks within heterozygous backgrounds should still be checked. The map length also varied between chromosomes relative to the pseudo-map, from −9.7% to +14.5%, which points to chromosome-specific features, such as structural variation or distortion, in addition to technical effects.

### Distribution of recombination along and among chromosomes

Recombination was not homogeneous along chromosomes or among them. Physical-to-genetic ratios ranged from 212 to 272 kbp/cM, and the proportion of individuals without a crossover on a chromosome increased about ten-fold from the largest to the smallest chromosomes. The fact that this proportion was always below the Poisson expectation is consistent with an obligate crossover and with crossover interference, although our data do not allow us to quantify interference directly (a backcross population would have been appropriate for interference estimation).

Crossovers were concentrated in discrete peaks, which may be more pronounced in an inter-subspecific (*indica* × *japonica*) cross, because divergent or structurally different regions restrict where recombination can occur. This should be reconciled with the report that the megabase-scale crossover landscape is largely independent of sequence divergence in Arabidopsis^14^: the two are not necessarily in conflict, because our peaks are at the sub-megabase scale. Comparing the F2 landscape with the WGS-based NAM populations at a 1-Mb window will show whether and how the megabase-scale pattern is conserved in rice.

### Hotspot characteristics

The excess of hotspots on long arms is mostly explained by arm length, since the number of hotspots per Mb was similar between arms (apart from the short arms of chromosomes 4 and 10). Differences in hotspot size are more likely to reflect polymorphism than arm identity: on chromosome 7 the largest hotspot lies in a long, almost monomorphic region between IR64 and Azucena, where crossover positions are poorly resolved. Because a breakpoint is assigned to the interval between two SNPs, the same number of crossovers falls on fewer sites where SNPs are sparse, which inflates counts per site and enlarges apparent hotspots. We therefore interpret hotspot size and intensity cautiously. We are currently exploring normalized counts by SNP density or by interval length. The larger pseudo-centromere of chromosome 8 and the differences among chromosomes in hotspot arm distribution may reflect homology differences between large regions of the two genomes. Whether hotspots on smaller chromosomes occupy the same positions because fewer positions are available is an open question that the comparison with the SSD hotspots may help to address.

### Chromosome size and recombination rate

Recombination rate in rice has already been analyzed in relation to chromosome size^16^, and in many plants smaller chromosomes tend to have higher cM/Mb, as discussed by Brazier and Glémin^21^. In our data the rate increased weakly with chromosome size (R^2^ = 0.50), and the three largest chromosomes had the highest rates. The result may be partly driven by chromosome 3, where segregation distortion probably caused some false-positive crossovers because filtering was perhaps too lenient on this chromosome. Repeating the analysis after stricter filtering of chr03, and placing rice within the Brazier and Glémin data for other species, would allow to test the robustness of this result.

### Limitations

The main limitation is what could be called a hotspot dilemma. Large regions of chromosomes 1 and 7 are almost monomorphic between the parents and recombine at high rates, as expected; hotspots are easy to detect there, but crossovers are hard to place precisely because few variants are available. Adding small indels and k-mer based markers could refine crossover positions in these regions. In addition, all results come from a single cross between two genotypes, so hotspot positions may be specific to this parental combination; a cross between less divergent parents would give a complementary view, although with fewer markers and therefore lower precision.

## Conclusion

The combination of a large population size – almost 2,000 samples –, whole-genome sequencing at sufficient depth that produced nearly a million SNPs and efficient imputation allowed us to generate an ultra-fine recombination map in rice, one of the most precise genetic maps in crops so far.

In 1988, Burr and his collaborators^17^ wrote in their famous article: “*When molecular markers are used, the population size cannot be too large or the task becomes burdensome. In the present work we used populations of 41 and 48 lines. […] It seems unlikely that molecular geneticists will use significantly larger populations*.”. They used 62 molecular markers, which was considered as a well saturated map at the time. Genomics, statistics, robotics and bioinformatics have improved genetics to an unimaginable magnitude at the time of the rise of DNA molecular markers.

## Materials and methods

### Plant materials and DNA extraction

The F2 population development and DNA isolation were done at the Alliance Bioversity-CIAT (ABC) center in Palmira, near Cali, Colombia. The *O. sativa* accessions IR64 (*indica* group, elite line of the International Rice Research Institute, Philippines) and Azucena (*tropical japonica* group, Philippines landrace) were crossed using IR64 as female and Azucena as male. The resulting plants were verified as true F1 hybrids using a set of 12 SSR markers (data not shown), then self-pollinated until obtaining at least 3,000 F2 seeds. The SSD population was developed from the same cross at IRD, Montpellier, France, until the F7 generation, then was further selfed until the F12 generation at ABC-Palmira. The seeds were sowed in trays in the ABC-Palmira screenhouse. Leaf samples were collected for DNA extraction from 2,000 F2 plants, 212 SSDs and the parental lines. Genomic DNAs were obtained using the same protocol used for a previous genotyping of a nested-association mapping population^7^.

### DNA sequencing

The whole-genome, PacBio-based sequence assembly of the male parental line Azucena was retrieved from the GenBank SRA repository^18^ (Azucena SRA ID PRJNA424001). Importantly, this sequence was obtained from the same seed source as the one used for crossing.

DNA samples of the 2,000 F2 individuals, 212 SSD lines and the parental lines were shipped to Genoscope (Evry, France) for shallow short-read sequencing. DNA libraries were generated using a Genoscope-proprietary protocol^19^. Short reads were paired-end, 150 bp-long and generated with the Illumina NovaSeq sequencer. Sequencing samples were arranged in Illumina runs with the goal of obtaining coverage of at least 2X depth per sample.

In order to provide a “ground-truth” reference for quality check of called and imputed F2 genotypes, 20 of the 2,000 F2 individuals were sequenced at a greater depth of ∼20X. The parental DNAs were also sequenced at ∼35X depth to maximize the genotype imputation quality.

### Genotype calling and imputation

#### Quality control, mapping and SNP calling

Quality control of reads that passed the Illumina quality filters was performed using an in-house process, identical to^19^, except for the SortMeRNA step. Clean reads were then processed using a Snakemake pipeline available at the IRD forge: DIADE / Recombination_landscape / Biparental LC-NGS Snakemake · GitLab, with an associated Conda environment to help improve reproducibility and repeatability. Briefly, in this workflow, reads are first aligned on the male parent Azucena’s reference genome, using BWA mem tools (0.7.17), then sorted, filtered (-f2 –min-MQ 20) and indexed using samtools (1.15). Processing 2,000 samples required some computational optimization. Thus, variants were first called between parental genomes only, using Freebayes (1.3.6). Having the parental genomes covered at ∼35X, allowed us to retain only the sites with enough coverage and mapping quality to constitute a “clean” SNPs dataset (--min-coverage 3 --skip-coverage 90 --min-base-quality 28 --min-mapping-quality 20). Output VCFs were then filtered using BCFtools (1.14) to retain only biallelic SNP sites that are homomorphic within each parent but heteromorphic between parents (using options -Oz -m2 -M2 -e ‘GT=“mis” || GT=“het” || COUNT(GT=“AA”)=N_SAMPLES || COUNT(GT=“RR”)=N_SAMPLES’). Next, the reference genome was split in 10 regions per chromosome. The SNP calling was then run for all samples, per region, using Freebayes but calling only the discriminant sites found between parents (-@ to specify the filtered parental VCF, -t to specify the region, --only-use-input-alleles to consider only parental alleles). Because F2 samples are shallow-sequenced, the same filters for base and mapping quality as for the parents were applied, but the minimum threshold for the coverage and for the alternate read count was set to 1 to call heterozygosity at a given site (--min-base-quality 28 --min-mapping-quality 20 --min-coverage 1 --min-alternate-count 1). Finally, the different regions were concatenated to reconstruct the chromosomes and to produce one final VCF per chromosome, using BCFtools “concat” (Figure 8).

**Figure 7.**
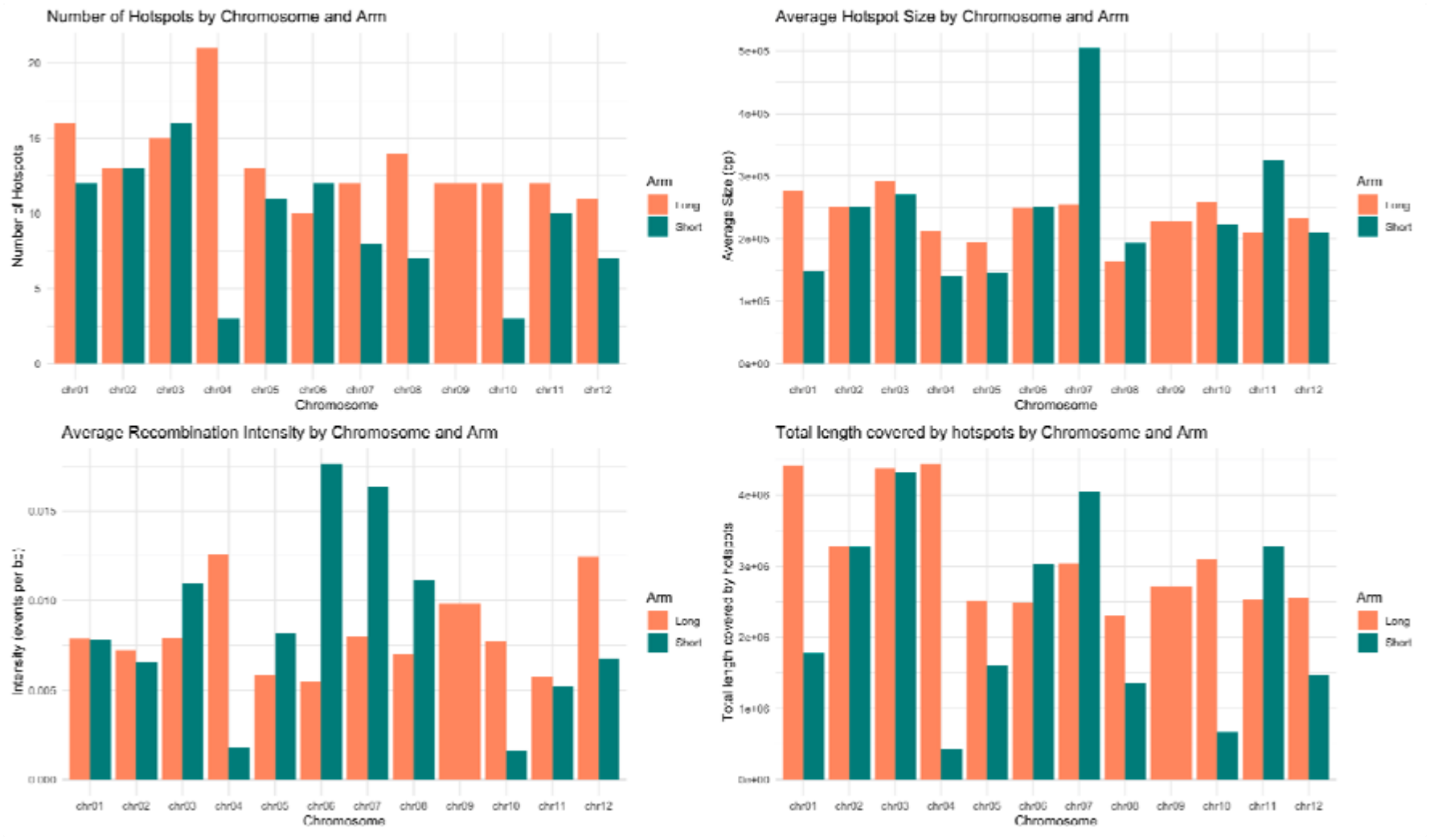
Distribution and characteristics of hotspots based on transitions count per site across chromosomes and arms

**Figure 8.**
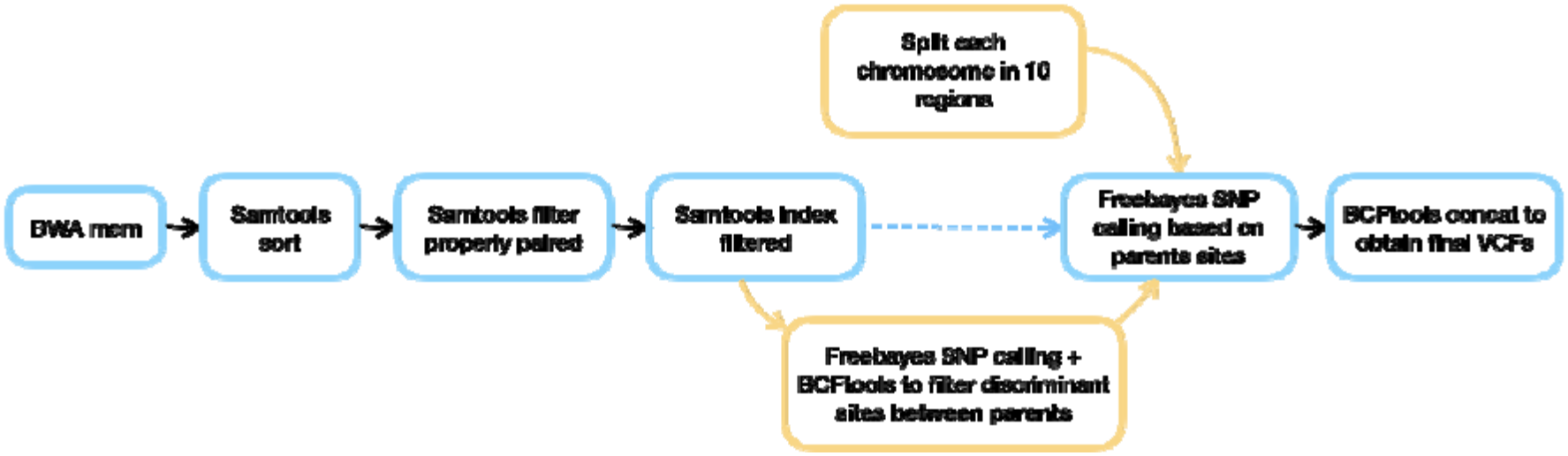
Schematic representation of the workflow used to process F2 data in this study. These steps are all included in a Snakemake workflow.

#### Genotype imputation

SNP calling from shallow sequencing data produces noisy and incomplete genotype data^11^. It is thus necessary to proceed to data imputation, which, in the case of genotypic data, consists in different kinds of treatments, such as guessing missing genotypes, correcting wrongly called SNP states or removing SNP sites incoherent with the allelic/genotypic frequencies in their immediate environment or with general Mendelian laws.

We carried out the genotype imputation from the raw VCFs with NOISYmputer v. 1.0.1^11^, which is specially designed to precisely and quickly impute noisy data generated from shallow sequencing of bi-parental populations – like the present F2 population –, with the set of parameters detailed in the Supplementary data S4. This produced a set of imputed ABH-genotype matrices, encoded as .CSV, where “A” is the code for homozygous IR64, “B” for Homozygous Azucena, “H” for heterozygous and “-” for missing data. Note that one specificity of NOISYmputer is that it provides, for each recombination breakpoint (or crossover) identified, not only the estimated position of the breakpoint, but also a support interval in which the likelihood ratio for the presence *versus* absence of the breakpoint is superior to a given threshold (10 by default).

#### Quality check of imputed genotypes

The set of 20 samples that were sequenced at ∼20X depth was visually inspected using the .VCF files of chromosome 1 displayed on the IGV genome browser to determine the positions of all their recombination breakpoints (“eagle-eye” breakpoints). The position of each breakpoint was defined as the average position between the two SNPs surrounding a transition from a genotype to any other genotype. The sequence data were then subsampled to 3X using SeqKit v2.10.1 to form a set of pseudo-3X samples that were imputed with the rest of the 2,000 F2 samples using NOISYmputer. Using customed a Python script, we verified for each sample whether its 20X “eagle-eye” breakpoint positions fell, or not, within the support interval of a breakpoint position identified by NOISYmputer for the same sample. If the breakpoint position fell within the support interval and the transition type matched (e.g A=>H, H=>B, etc.), the breakpoint was considered correctly identified by NOISYmputer. Additionally, we assessed the accuracy of the estimated position by measuring the distance in base pairs and SNP number between the “eagle-eye” breakpoint position and the imputed position.

### Sample filtering

Samples with extremely high numbers of COs indicate probable pollen or DNA contamination at different steps of data generation. After a first round of genotype imputation, carried with NOISYmputer’s option ‘small chunks detection’ set to off to avoid over-correction, COs were counted in each F2 sample. The distribution of COs in the 2,000 samples showed that 28 samples had high CO numbers (82-2,506), departing severely from the observed mean CO number (38.73). Those F2 samples were thus removed from the analysis, leaving a set of 1,972 individuals that were imputed again with ‘small chunks detection’ set to on.

### Crossover dataset, breakpoint positions and recombination rate

NOISYmputer (v. 1.0.1) generates highly saturated genetic maps despite the input being shallow-sequencing data. Among all outputs, NOISYmputer furnishes a comprehensive list of recombination breakpoints, with confidence intervals that, for instance, can be used to estimate the quality of imputation. NOISYmputer also generates, for each marker, the recombination rate with the previous marker and the absolute map position (cM) along the chromosomes. This output was used without any modification for the “raw” analyses; smoothed results of recombination rates along the genome in sliding windows along each chromosome were also computed for the “windowed” analyses.

### Centromere estimations

Using the distribution of a centrophile Class I LTR (CRR) and the CentO sequence of AA rice genomes on the Azucena reference genome, we estimated the putative positions of centromeres. We used the 2.5% extreme positions of their distribution on each chromosome to then look for the closest position (left and right) for which at least one recombination event can be observed among the 1,972 samples. This defines the pseudo-centromeric regions considered later on. These regions were removed for the analyses of recombination rate along the chromosome. The “short” and “long” arms positions were deduced from the pseudo-centromere boundaries.

### Hotspots identification

We used the number of transitions (crossovers) per site across the population, provided in the map file output of NOISYmputer, to identify sites presenting an excess of recombination events, meaning sites having a transition count superior to the 97.5 quantile of the set of analyzed positions. These analyses were conducted for each arm of each chromosome separately to compensate for differences in recombination rate between chromosomes and between arms of the same chromosome.

### Chromosome size vs. recombination rate

We used a similar methodology as in Brazier et Glémin (2022)^21^ to analyze variations of local recombination rate in function of chromosome size.

## Acknowledgments

We are grateful to: Christine Tranchant-Dubreuil (IRD, Montpellier, France) for her help with retrieving the Rice_WGS data; Emmanuel Guiderdoni (Cirad, Montpellier, France) for coordinating the LANDSREC project ; François Sabot (IRD, Montpellier, France) for coordinating the IRIGIN project; Stephen Dellaporta (Yale University) for sharing the high-quality DNA extraction protocol; the Institut Français de Bioinformatique (IFB) for providing computing resources.

## Contributions

CT: data analysis, genotype imputation check, manuscript writing

AB: NOISYmputer Java code

KL & SE: DNA libraries and sequencing

NF: supervision of crossing experiments, greenhouse operations and DNA preparation

ML: project design, imputation algorithm conception, manuscript writing

## Data availability statement

The raw and processed data are available from the corresponding author upon reasonable request. They will be released on a Dataverse site after acceptance of this manuscript.

