## Supplementary figures and images for "Ultra-fine recombination landscape of rice"

### Supplementary data S3

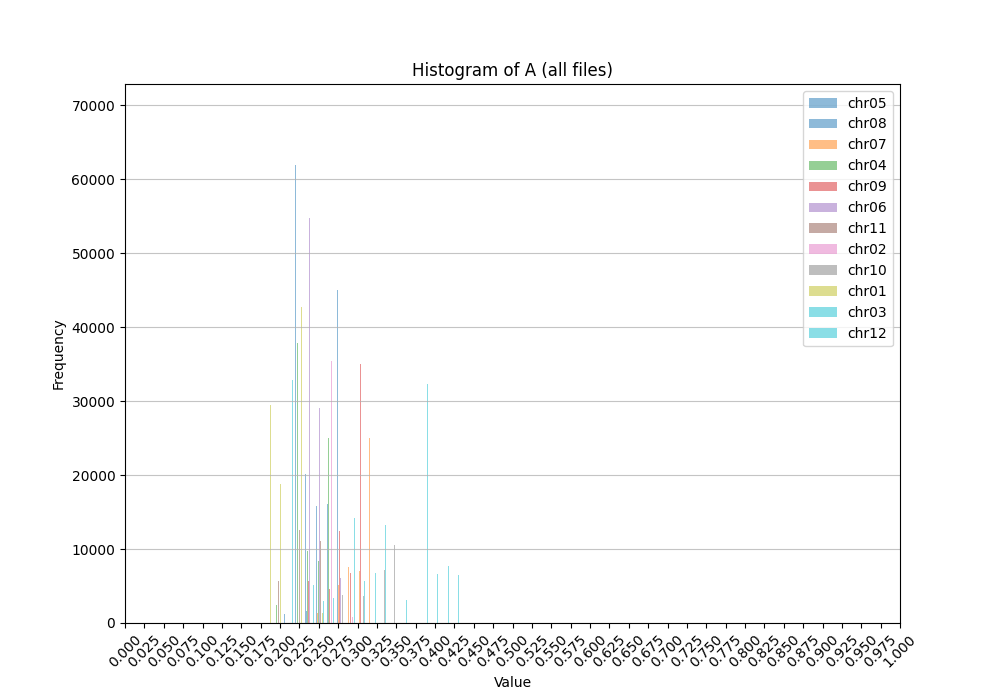

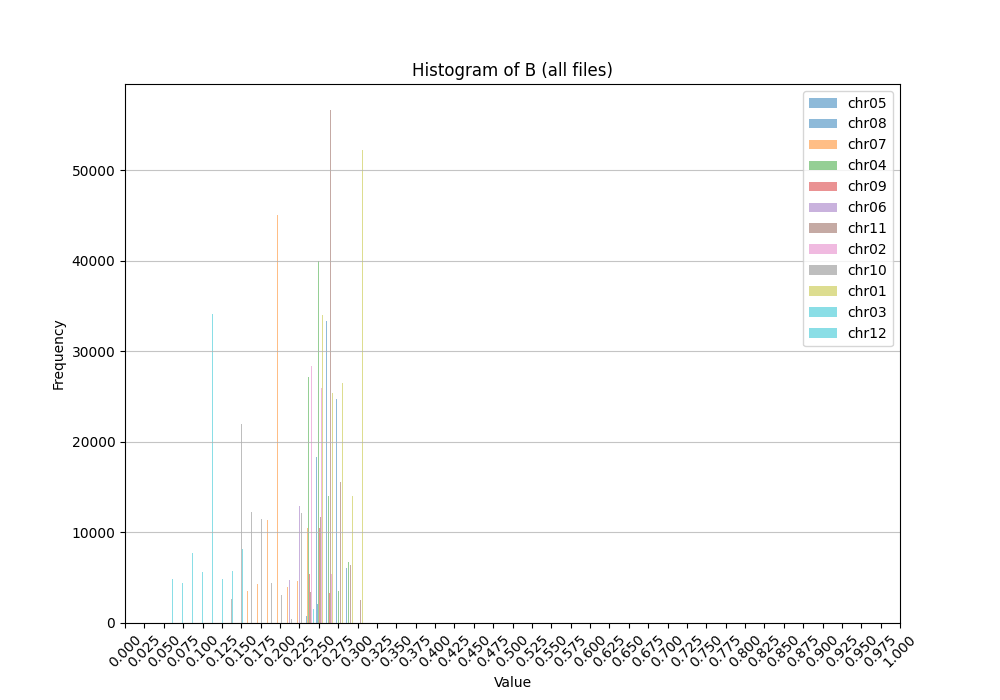

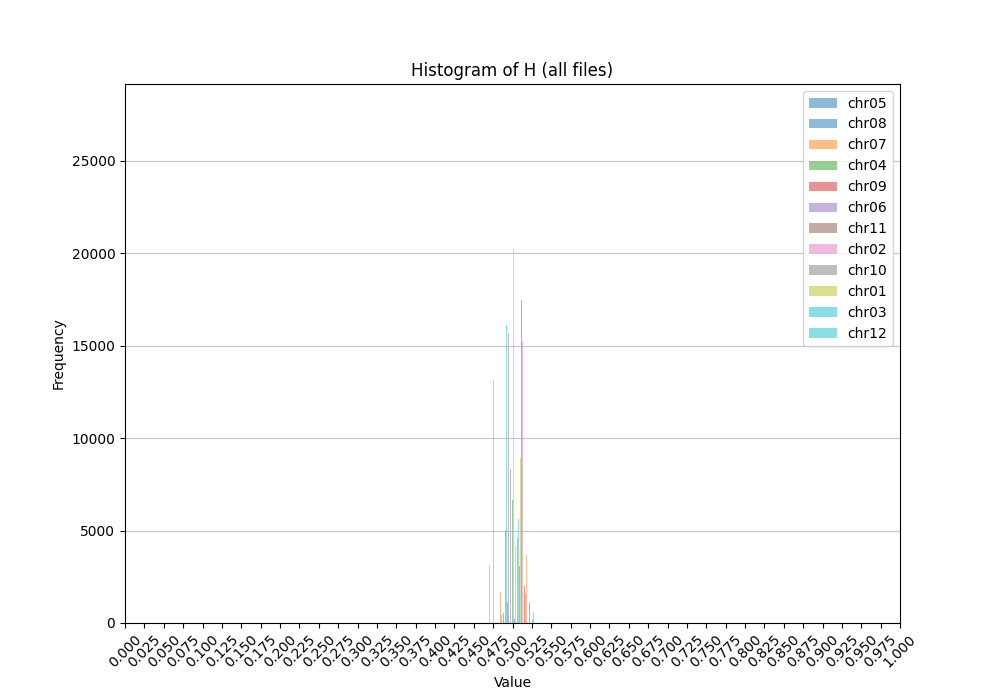
