## Supplementary data S4 for "Ultra-fine recombination landscape of rice"

## NOISYmputer parameters file for IR64xAzucena WGS 
## M Lorieux, August 2026

##### INPUTS & OUTPUTS #####

## FILES & FOLDERS
## Indicate the path to the VCF file to impute
filePath=VCFs/clean_1972_F2s_chr12.vcf.gz
## By default, result files are stored to a 'NoisymputerResults' sub-directory in the current working folder
param.criterias.resultFileDirectory='NoisymputerResults_alphaChunk=5e-3_newFilters'

## OUTPUTS: FILE FORMATS & INTERMEDIATE RESULTS
## Supported export format for imputed data are : CSV_BYTE, CSV_ABH, HAPMAP or VCF
exportFormat=CSV_ABH
## Store intermediate results files, false by default
keepIntermediateResults=true

## POPULATION TYPES; PARENTS
parent1=Parent30xIR64
parent2=Parent30xAzucena
## Population type (F2, BC1, SSD, DH, BCSSD, BC1F3). Default is F2
popType=F2

##### PRE-IMPUTATION FILTERING #####

## Specify the chromosome name you wish to impute as written in the contig column of the input VCF (e.g., chr01). 
## If one would like to specify a narrowed region on a chromosome, it can be achieved using the following syntax: chromosome:start-stop (e.g., chr1-10000:30000, chr2-12300-45021).
# regions=chr01
#regionsFile=regions.bed
#excludedRegions=chr01:20520-31200
#excludedRegionsFile=excludedRegions.bed

## FILTER ON READS
## Filter out SNPs with too few or too many reads (total reads of the SNP). By default, there is no filter on SNP reads number
# minReadsVariant=1972
# maxReadsVariant=50000
## Filter out data with too few or too many reads (per datapoint). By default, minReadsDP=1 and maxReadsDP=10*meanSampleReadsNumber
# minReadsDP=1
# maxReadsDP=10

## FILTER OUT SNPs ON MIN AND MAX ALLELE FREQUENCIES
## See the 'Advanced users section for more filtering options'
## Set filterVariantsOnGenotypicFrequencies to false to skip step 2 (true is default)
filterVariantsOnGenotypicFrequencies=true
## filter on frequencies
param.criterias.minFreqMD=0.1
param.criterias.maxFreqMD=0.6

param.criterias.minFreqA=0.1
param.criterias.minFreqB=0.1
param.criterias.minFreqH=0.05

param.criterias.maxFreqA=0.6
param.criterias.maxFreqB=0.7
param.criterias.maxFreqH=0.3

## FILTER OUT REDUNDANT LOCI
## Set filterOutRedundant to true to remove redundant loci
#filterOutRedundant=false

## CORRECT OBVIOUS ERRONEOUS HTZ 
## Set correctFalseHTZ to true to correct obvious false heterozygous
## Do NOT set to true for populations with high expected heterozygosity, e.g, F2, BC1, BC1F3
#correctFalseHTZ=false

## DETECT INCOHERENT SNPS
## Set filterOutIncoherent to false to skip this step
filterOutIncoherent=true
## The fillingMissingData step will be skipped for F2 population (even if set to true) 
#fillMissingDataBefore=false
## Use a window size (in number of SNPs) that covers at least half of the expected size of the largest structural variation
incoherentHalfWindowSize=2500
chi2alpha=0.000001
## tryOtherPhase is used to rescue SNPs from filtering if their parental genotypes have been incorrectly assigned
#tryOtherPhase=false

##### IMPUTATION #####
# errorA is the probability of observing a B read whereas the genotype is truly A
errorA=0.003
# errorB is the probability of observing an A read whereas the genotype is truly B
errorB=0.003

## Imputation Step 1
imputeHalfWindowSize=30
genoLRthreshold=1

## Imputation Step 2
alphaFillGaps=0.01

## Imputation step 3
## calculate errorA and errorB on imputed data before running step3
recalculateErrorsBeforeStep3=true
## breakpoint loose interval
alphaBreakpointLooseInterval=0.05
## window used to determine breakpoint position. Default is imputeHalfWindowSize/2
breakpointHalfWindowSize=15
## drop value for p to define the support interval around the breakpoint position
dropBreakpointSupportInterval=1

##### POST-IMPUTATION FILTERING #####

## DETECT IMPROBABLE CHUNKS
## set detectImprobableChunks to false to skip this step (default is true)
detectImprobableChunks=true
## Use a large window size (in number of SNPs) to make sure that all chunks will be checked
smallChunkMaxSize=10000
chunkEnvironmentMultiplier=0.51
## Threshold to discard improbable chunks
alphaChunk=0.0025

## REMOVE ALIEN SEGMENTS
## Set filterOutAlienSegments to false to skip this step (default is true) 
filterOutAlienSegments=true
newAlienMethod=true
alienMaxWindowSize=1000
alienMaxRF=0.02
minInflationcM=0.4
minInflationPercent=40
transitionsNbMinForHS=10
minAlienSize=15
maxStartAlienOffset=20

## COLLAPSE MATRIX --- 
## Set collapseSnps to true generate a collapsed matrix of imputed snps as final output.
collapseGenoMatrix=true
keepBothBreakpointMarkers=true

## GENETIC MAP CALCULATION
## Expected average recombination ratio – physical distance/genetic distance (in base pairs per centimorgan)
bpPercM=240000
## MappingFunction used to convert recombination fraction to cM can be KOSAMBI, HALDANE or NONE
mappingFunction=KOSAMBI
## Calculate genetic map using residual heterozygous sites in SSD (RIL) population
useHtzinSSD=true
## Filter out individuals or lines with too few or too many crossovers (genotype transitions)
minTransitions=0
maxTransitions=15
